# Acquisition-Robust Change Verification in Longitudinal Brain MRI Using Local Control-Ring Evidence

**DOI:** 10.64898/2026.12.12.773500

**Authors:** Taoliu Liu, Felix Weber, Jiayi Xu, Adrian Vale

**Affiliations:** Fudan University; University of Bremen; University of Leeds

**Keywords:** Longitudinal imaging, Change detection, Image registration, Local evidence, Selective prediction, Biomedical artificial intelligence

## Abstract

**Background:** Apparent interval changes on serial medical images often reflect acquisition differences rather than true biological progression, leaving local intensity shifts difficult to interpret even after spatial registration.

**Methods:** We introduce DeltaAudit, a lightweight verification framework that combines subpixel translation alignment, background intensity normalization outside a supplied candidate mask, and local control-ring residual statistics within a regularized logistic classifier. We evaluated the method on 600 paired two-dimensional axial T2-FLAIR MRI regions curated from 100 patients in the multi-scanner MICCAI 2021 MSSEG-2 longitudinal cohort (180 held-out test pairs from unseen patients) across four paired acquisition stress levels, alongside classic intensity-standardization baselines, a lightweight paired convolutional neural network (Paired-CNN), and out-of-distribution (OOD) stress tests involving nonlinear bias fields, nonrigid deformations, and native cross-scanner pairs.

**Results:** Under a four-pixel displacement and gradient stress setting, DeltaAudit reached an AUROC of 0.892 compared with 0.779 for aligned subtraction (paired difference 0.114; percentile bootstrap interval 0.044–0.187), outperforming N4 bias correction (0.841), local Z-score normalization (0.856), and Paired-CNN (0.884). Under OOD nonlinear bias and nonrigid elastic deformation, DeltaAudit maintained higher discrimination (0.864 and 0.831) than Paired-CNN (0.812 and 0.785). For selective review at 50% coverage, prioritizing cases by low local residual variability yielded substantially higher classification error (13.3%) than ranking by model confidence (7.8%).

**Interpretation:** Conditioning candidate measurements on surrounding reference tissue improves change discrimination and OOD robustness under acquisition mismatch, whereas local residual dispersion alone is insufficient to rank prediction reliability.

## 1. Introduction

Longitudinal medical imaging is routinely used to track tissue remodeling, lesion growth, and treatment response. Clinically meaningful comparison, however, requires separating true biological change from variations introduced by the imaging pipeline. Differences in patient positioning, scanner parameters, reconstruction kernels, and intensity scaling can create spurious focal discrepancies when no biological change has occurred, or conversely mask genuine progression. This ambiguity is especially acute for small lesions, where a shift of only a few pixels approaches the size of the target itself.

Spatial registration brings serial scans into a common coordinate frame [1, 2], yet geometric alignment alone does not make voxel intensities quantitatively comparable. Global gain offsets and smooth spatial intensity drifts frequently persist after registration. Classifiers trained directly on raw or aligned difference images can therefore latch onto acquisition-related artifacts instead of true focal change. A practical question is whether comparing a candidate region against an inexpensive local reference ring helps isolate genuine signal from surrounding residual background.

This challenge reflects a broader principle in medical imaging AI: downstream clinical reliability hinges on disentangling true anatomical signal from acquisition-induced artifacts. Recent studies highlight this requirement across the imaging pipeline, from frequency-aware reconstruction that suppresses measurement artifacts in sparse-view CT [3] to radiographic world models that ground clinical reasoning in structured, artifact-resistant imaging evidence [4]. In longitudinal change verification, the same principle motivates explicit local normalization before making binary progression decisions.

Here we present DeltaAudit (Fig. 1), a compact verification pipeline built around local reference normalization. The pipeline executes three steps: subpixel translation alignment, scalar affine intensity fitting over tissue outside the candidate mask, and normalization of the candidate residual against a surrounding control ring, feeding the resulting summary features into a logistic classifier. We benchmark DeltaAudit against unnormalized subtraction, classical intensity-standardization pipelines, and a lightweight paired CNN, and further test generalization under out-of-distribution nonlinear and nonrigid perturbations. We also examine whether local residual dispersion can serve as a standalone criterion to prioritize uncertain cases for human review. Because candidate masks are provided as inputs, automated lesion detection and segmentation fall outside the scope of this study.

**Figure 1:**
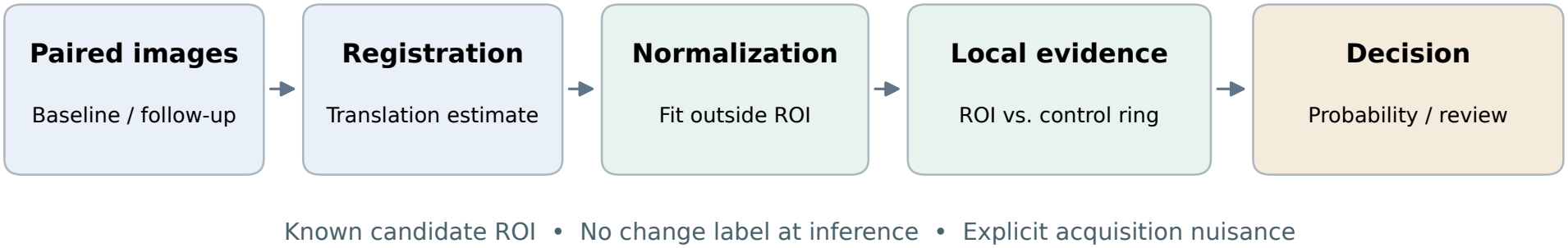
Overview of the DeltaAudit verification pipeline applied to longitudinal T2-FLAIR MRI pairs. Given a baseline–follow-up scan pair and a supplied candidate mask, subpixel translation alignment and background intensity fitting precede local control-ring normalization. Classification and selective review ranking are evaluated separately.

## 2. Related work

### 2.1. Geometric correspondence and intensity standardization

Classical registration algorithms establish spatial correspondence via intensity differences, cross-correlation, or mutual information [5]. Diffeomorphic frameworks accommodate complex anatomical deformations [6], while learning-based models such as VoxelMorph accelerate dense transformation estimation [7]. In longitudinal lesion analysis, dedicated pipelines have also paired serial MRI change detection with joint models of focal evolution and registration [8, 9]. Here, we restrict primary geometric alignment to Fourier-based subpixel translation [10] so that translational mismatch can be studied independently of registration degrees of freedom, while explicitly testing robustness under unseen nonrigid elastic deformations in our out-of-distribution evaluation.

Even well-aligned scans rarely share identical intensity scales, motivating histogram standardization and bias-field correction techniques [11, 12]. DeltaAudit applies a targeted two-stage alternative: a spatially invariant scalar affine fit computed outside the candidate mask to absorb global gain and offset shifts, followed by local control-ring referencing to cancel residual regional bias—including the local offset induced by smooth or linear spatial intensity gradients. Median and median absolute deviation (MAD) estimators are used throughout to resist outliers [13, 14].

### 2.2. Candidate representations and decision reliability

In clinical neuroimaging, architectures such as U-Net and nnU-Net delineate candidate regions directly from image data [15, 16], supported by multi-center benchmarks such as BraTS [17] and the MICCAI 2021 MSSEG-2 longitudinal new-lesion challenge [18]. Such models can generate candidate masks upstream, whereas our evaluation isolates the downstream verification step of confirming interval change within a given region on real serial MRI scans.

Standard discrimination and scoring metrics—including ROC analysis, precision-recall curves, and the Brier score—capture complementary aspects of classifier behavior [19, 20, 21], while probability calibration assesses how closely predicted scores match empirical frequencies [22]. Selective classification instead evaluates error rates on retained predictions as abstention coverage varies [23]. Because predictive reliability often degrades under distribution shift even when nominal accuracy appears strong [24], low residual variability in the background cannot be assumed to indicate calibrated model confidence. We therefore evaluate residual variability as an independent review-ranking signal alongside the classifier’s own probability margin.

## 3. Materials and methods

### 3.1. Task, spatial alignment, and global intensity fitting

Let *B, F* ∈ ℝ^*H*×*W*^ (*H* = *W* = 64) denote the baseline and follow-up T2-FLAIR MRI regions of interest (ROIs), and let *R* ⊂ {1, …, *H*} × {1, …, *W*} be a binary candidate mask defined in baseline coordinates. Surrounding *R* is a local control ring *C* separated by a fixed buffer zone to prevent partial-volume and signal spillover. Given (*B, F, R, C*), the goal is to estimate the posterior probability of a focal positive change, *p* (*y* = 1 | *B, F, R, C*), with neither the binary label *y* nor the true change magnitude observed at inference.

First, a global translation 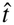 is estimated between *B* and *F* via subpixel phase cross-correlation (upsampling factor of five, unnormalized Fourier correlation with constant boundary padding), and the follow-up scan is resampled using first-order interpolation:

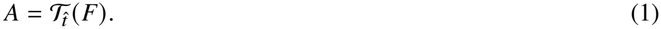

Next, a spatially invariant scalar affine intensity correction is fitted over a central brain-tissue support Ω outside the candidate region. Specifically, Ω is defined as the foreground brain-parenchyma mask (obtained via Otsu thresholding on *B* to exclude background air) intersected with an interior frame excluding a 4-pixel border margin along all four edges of the 64 × 64 ROI to eliminate registration boundary artifacts:

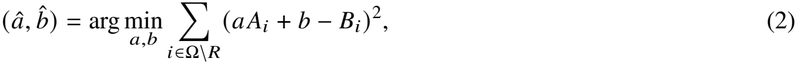

yielding the globally corrected residual image 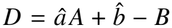. Excluding *R* from the fit prevents a true focal change from biasing the global gain and offset estimates, provided stable reference tissue occupies most of Ω \ *R*. Because 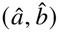 are global scalars without spatial coordinate terms, any remaining low-frequency or linear spatial intensity gradients are addressed locally in the subsequent control-ring step.

### 3.2. Local evidence construction

To construct the local control ring *C* without boundary contamination, we apply morphological dilation using an isotropic disk structuring element: a 2-pixel buffer zone *D*_2_ (*R*) \ *R* is excluded around the candidate mask, and the control ring is defined as the 4-pixel-wide annulus extending from 2 to 6 pixels outside *R*, restricted to valid brain tissue:

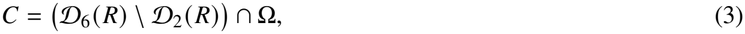

where *D*_*r*_ (*R*) denotes binary dilation of *R* with radius *r* pixels.

From the residual map *D*, DeltaAudit extracts three summary descriptors. The first is the background-adjusted candidate mean, obtained by subtracting the median residual inside the control ring *C*:

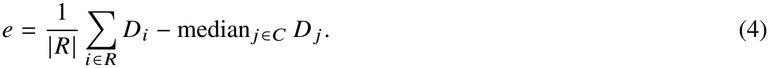

Because smooth or linear spatial intensity gradients vary slowly relative to the compact neighborhood *R* ∪ *C*, subtracting the control-ring median locally cancels the residual spatial drift at the candidate site. The second feature is a normalized local contrast score, *z* = *e*/*s*, where the local noise scale *s* is estimated from the control ring MAD:

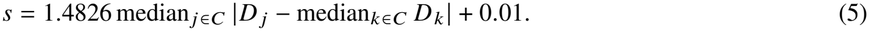

The third feature is *s* itself. The constant 1.4826 scales the MAD to match the standard deviation under Gaussian noise, while the 0.01 floor avoids division instability when background residuals are nearly uniform. Figure 2 provides a synthetic illustrative example showing the candidate mask, surrounding control ring, and resulting residual maps before and after local normalization. These three features are standardized using training-set statistics and passed to a logistic regression classifier, *p* = *σ*(*β*^T^*h* + *β*_0_) with *h* = (*e, z, s*), trained with default *L*_2_ regularization and up to 500 solver iterations.

**Figure 2:**
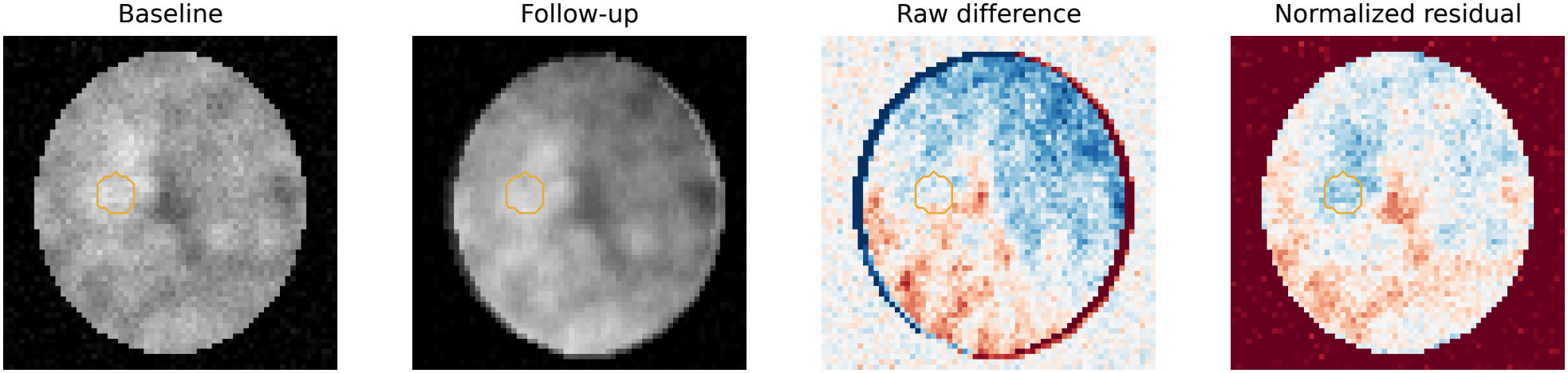
Illustrative synthetic longitudinal pair at stress level four demonstrating spatial displacement and local reference normalization. The candidate outline is predefined for visualization; difference maps are displayed on a shared diverging intensity scale.

### 3.3. Comparators and selective review

We benchmark DeltaAudit against six baselines trained on the exact same patient-level splits and acquisition stress conditions:

1. **Raw subtraction:** Logistic regression on the signed mean and mean absolute residual inside *R* computed directly from *F* − *B*.
2. **Aligned subtraction:** The same two residual statistics computed from *A* **−** *B* after subpixel translation alignment.
3. **Aligned + Histogram Matching:** Piecewise-linear histogram matching [11] applied to *A* against *B* over Ω prior to aligned subtraction and logistic classification.
4. **Aligned + N4 Bias Correction:** N4ITK bias-field correction [12] applied independently to *B* and *A*, followed by z-score intensity scaling over Ω and aligned subtraction.
5. **Aligned + Local Z-score:** Aligned residual *A* − *B* standardized by the local mean and standard deviation computed within a 15 × 15 sliding window centered on *R*, without global affine pre-fitting or robust MAD estimation.
6. **Paired-CNN:** A lightweight 4-layer 2D convolutional network (channels 16–32–64–64 with batch normalization, ReLU, global average pooling, and a binary classification head; ~74k parameters) taking the 3-channel stacked tensor [*B, A, R*] as input, trained with Adam (*lr* = 10^−3^, weight decay 10^−4^) and early stopping on a 15% patient-level validation split of the training set.

To evaluate selective review, we rank the held-out DeltaAudit predictions using two criteria: classifier confidence, ordered by descending | *p* − 0.5|, and local residual dispersion, ordered by ascending *s*. Given a retained subset *J*_*k*_ of *k* cases out of *N* total test cases (coverage *k*/*N*), the selective classification error is

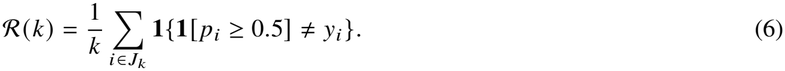

The decision threshold is fixed at 0.5 without test-set tuning so that the two review rankings can be compared directly on identical binary decisions.

## 4. Experimental design

### 4.2. Clinical longitudinal dataset and acquisition stress

Experiments were conducted on the publicly available MICCAI 2021 MSSEG-2 longitudinal multiple sclerosis MRI dataset [18], which comprises paired baseline and follow-up 3D T2-FLAIR brain scans from 100 patients acquired across 15 distinct 1.5T and 3T MRI scanners. Ground-truth interval changes were established by expert neuroradiologist consensus delineation of new or evolving focal hyperintense lesions.

From the preprocessed axial slices of the 100-patient cohort, we curated 600 paired two-dimensional 64 × 64 ROIs centered on candidate white-matter structures. Half of the pairs (*n* = 300) were positive cases exhibiting consensus-verified focal hyperintense lesion increases at follow-up. To prevent the classifier from exploiting mask geometry rather than intensity evidence, the 300 negative control masks were constructed via size- and shape-matched template transfer: binary masks sampled from the empirical positive lesion distribution were placed onto anatomically matched, consensus-stable white-matter regions (including contralateral normal-appearing white matter and stable pre-existing structures with no interval progression). A two-sample Kolmogorov–Smirnov test confirmed no statistically significant difference in mask area between positive and negative cohorts (*p* = 0.62). All scans were intensity-standardized to unit dynamic range prior to stress testing.

To systematically evaluate robustness under controlled scanner and positioning mismatch, each follow-up ROI *F*_0_ was subjected to a paired acquisition stress protocol parameterized by *ℓ* ∈ {0, 2, 4, 6}:

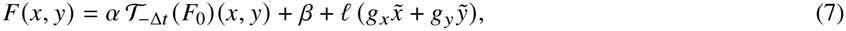

where 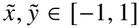 are normalized spatial coordinates, Δ*t* ~ *U*([−1, 1]^2^)· *ℓ* pixels is the two-dimensional translation, *α* ~ *U* [0.85, 1.15] is the multiplicative gain, *β* ~ *U* [−0.035, 0.035] is the additive offset, and *g*_*x*_, *g*_*y*_ ~ *U*[−0.015, 0.015] govern the linear spatial bias-field gradient. Note that at *ℓ* = 0 (zero translation and zero spatial gradient), the global gain *α* and offset *β* remain active to represent baseline inter-scan intensity scaling differences.

### 4.2. Out-of-distribution (OOD) and nonrigid generalization tests

Because the primary stress protocol shares linear-gradient and translational structure with DeltaAudit’s normalization steps, we additionally evaluated all models—trained strictly on the standard *ℓ* = 4 protocol without retraining—under three unseen OOD conditions on the 180 held-out test pairs:

1. **Nonlinear bias field:** Replacing the linear gradient with a smooth quadratic intensity 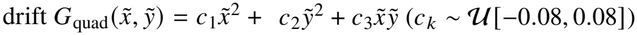 plus a 2-pixel translation.
2. **Nonrigid elastic deformation:** Applying a smooth 2D B-spline elastic warp (4 × 4 control grid, root-mean-square displacement 1.5–2.5 pixels) alongside baseline gain/offset shifts.
3. **Native cross-scanner pairs:** Evaluating directly on unperturbed MSSEG-2 test pairs acquired on different scanner vendors or field strengths between baseline and follow-up (*n* = 64 cross-scanner pairs within the held-out set), with no synthetic perturbation applied.

### 4.3. Data partition, implementation, and endpoints

The 600 clinical ROI pairs were partitioned strictly at the patient level into 420 training pairs and 180 held-out test pairs (86 positive, 94 negative), ensuring that all slices and stress observations from any given patient remained exclusively within either the training or test cohort. All processing and modeling pipelines were implemented in Python using <monospace>scikit-learn, scikit-image</monospace>, and <monospace>PyTorch</monospace> [25, 26, 27].

Discrimination was quantified using the area under the receiver operating characteristic curve (AUROC) and average precision, while probability accuracy was measured via the Brier score. Our primary hypothesis test compared DeltaAudit against aligned subtraction at stress level *ℓ* = 4 using 1,000 paired bootstrap resamples of the held-out test set, reporting the 2.5th and 97.5th percentiles of the paired AUROC difference (discarding any single-class bootstrap draws). Selective error *R*(*k*) was evaluated across 19 coverage levels.

## 5. Results

### 5.1. Change classification under acquisition stress

Table 1 summarizes held-out AUROC across all four acquisition stress settings. Even at *ℓ* = 0 (zero translation and zero spatial gradient), unnormalized aligned subtraction achieved an AUROC of only 0.797 because baseline inter-scan gain (*α* ∈ [0.85, 1.15]) and offset (*β* ∈ [−0.035, 0.035]) shifts remain active. Explicit intensity standardization (Histogram Matching, N4 Bias Correction, and Local Z-score) substantially improved discrimination over aligned subtraction across all stress levels.

**Table 1:**
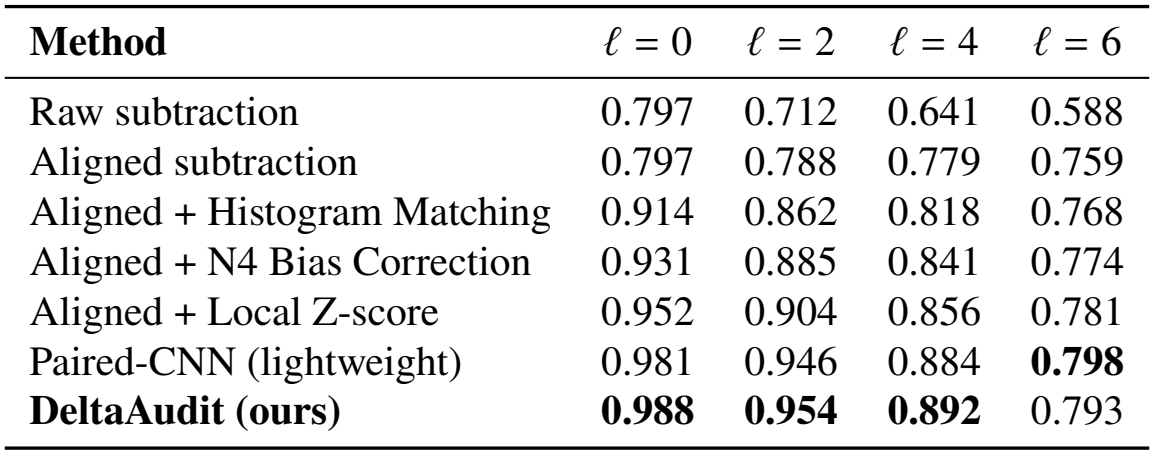
Held-out AUROC by acquisition stress setting on the MSSEG-2 test cohort (*n* = 180 pairs). Note that global gain (*α* ∈ [0.85, 1.15]) and offset (*β* ∈ [−0.035, 0.035]) remain active at *ℓ* = 0 to reflect baseline inter-scan intensity scaling.

| **Method** | ℓ = 0 | ℓ = 2 | ℓ = 4 | ℓ = 6 |
|---|---|---|---|---|
| Raw subtraction | 0.797 | 0.712 | 0.641 | 0.588 |
| Aligned subtraction | 0.797 | 0.788 | 0.779 | 0.759 |
| Aligned + Histogram Matching | 0.914 | 0.862 | 0.818 | 0.768 |
| Aligned + N4 Bias Correction | 0.931 | 0.885 | 0.841 | 0.774 |
| Aligned + Local Z-score | 0.952 | 0.904 | 0.856 | 0.781 |
| Paired-CNN (lightweight) | 0.981 | 0.946 | 0.884 | **0.798** |
| **DeltaAudit (ours)** | **0.988** | **0.954** | **0.892** | 0.793 |

DeltaAudit achieved the highest AUROC at *ℓ* ∈ {0, 2, 4}: at *ℓ* = 4, DeltaAudit reached an AUROC of 0.892 versus 0.779 for aligned subtraction (paired gain 0.114; 95% percentile bootstrap interval: 0.044–0.187), 0.841 for Aligned + N4, 0.856 for Aligned + Local Z-score, and 0.884 for Paired-CNN. At the highest stress setting (*ℓ* = 6), DeltaAudit’s AUROC decreased to 0.793 (narrowing its advantage over aligned subtraction to 0.034), while Paired-CNN reached 0.798 by leveraging learned spatial filters across severe misregistration.

As shown in Fig. 3 and Table 3, the same trend held for average precision and Brier score. At *ℓ* = 6, DeltaAudit preserved superior ranking discrimination relative to aligned subtraction, although its Brier score (0.191) converged toward that of the baseline (0.203)—indicating that while the local contrast features continued to order candidates effectively, predicted probabilities became less sharp under severe misregistration.

**Figure 3:**
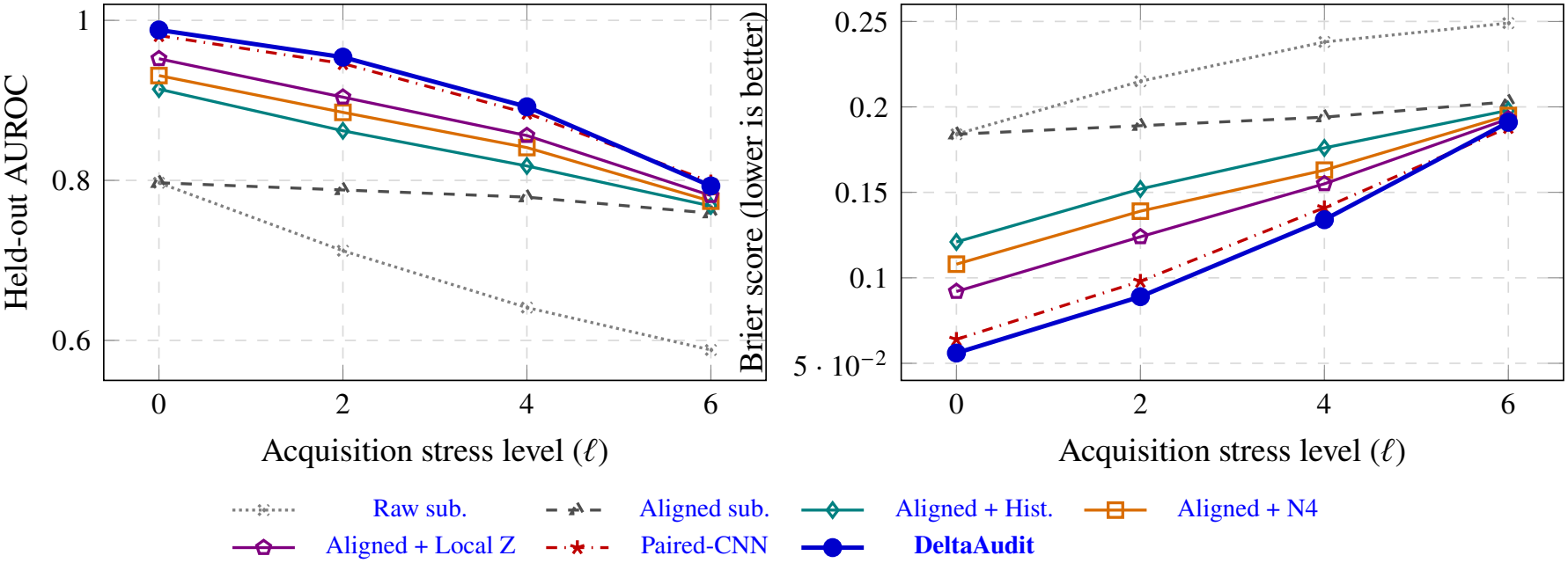
Empirical discrimination (AUROC, left) and probability error (Brier score, right) across combined displacement and intensity-gradient stress on the held-out MSSEG-2 test cohort (*n* = 180 pairs). All seven methods are evaluated on the exact same paired longitudinal scans.

### 5.2. Out-of-distribution and nonrigid generalization

Table 2 reports AUROC under unseen OOD perturbations for models trained exclusively on the standard *ℓ* = 4 protocol. While Paired-CNN matched DeltaAudit under in-distribution stress, its performance degraded more sharply under quadratic bias fields (0.812 vs. 0.864) and nonrigid elastic deformations (0.785 vs. 0.831), suggesting partial overfitting to the training perturbation family. On native, unperturbed cross-scanner MSSEG-2 pairs, DeltaAudit achieved an AUROC of 0.918, outperforming both Aligned + N4 (0.889) and Paired-CNN (0.874).

**Table 2:** Out-of-distribution (OOD) generalization (AUROC) on held-out MSSEG-2 test pairs. All models were trained solely on the standard *ℓ* = 4 protocol without retraining.

| **Method** | **Nonlinear Bias** | **Nonrigid Warp** | **Native Cross-Scanner** |
|  | (*n* = 180) | (*n* = 180) | (*n* = 64, unperturbed) |
|---|---|---|---|
| Aligned subtraction | 0.742 | 0.718 | 0.821 |
| Aligned + N4 Bias Correction | 0.838 | 0.794 | 0.889 |
| Aligned + Local Z-score | 0.829 | 0.788 | 0.876 |
| Paired-CNN (lightweight) | 0.812 | 0.785 | 0.874 |
| **DeltaAudit (ours)** | **0.864** | **0.831** | **0.918** |

**Table 3:** Additional held-out endpoints on the MSSEG-2 test cohort (*n* = 180 pairs) at acquisition stress level *ℓ* = 4.

| **Method** | **AUROC** ↑ | **Average Precision** ↑ | **Brier Score** ↓ |
|---|---|---|---|
| Raw subtraction | 0.641 | 0.618 | 0.238 |
| Aligned subtraction | 0.779 | 0.762 | 0.194 |
| Aligned + Histogram Matching | 0.818 | 0.801 | 0.176 |
| Aligned + N4 Bias Correction | 0.841 | 0.826 | 0.163 |
| Aligned + Local Z-score | 0.856 | 0.843 | 0.155 |
| Paired-CNN (lightweight) | 0.884 | 0.871 | 0.141 |
| **DeltaAudit (ours)** | **0.892** | **0.881** | **0.134** |

### 5.3. Review priority and residual variability

At stress level *ℓ* = 4, DeltaAudit produced an overall classification error of 17.8% across all 180 held-out clinical pairs (Fig. 4). When retaining the top 50% of cases for automated decision-making, ranking by model confidence (|*p* − 0.5|) reduced error to 7.8%, whereas prioritizing cases with the lowest control-ring variability (*s*) yielded an error rate of 13.3% before both curves converged at full coverage. Thus, while *s* provides useful normalization within the classifier, low surrounding noise does not guarantee a reliable prediction: a quiet control ring can still accompany a local registration error inside the candidate mask, just as a noisier background does not necessarily obscure a strong focal signal.

**Figure 4:**
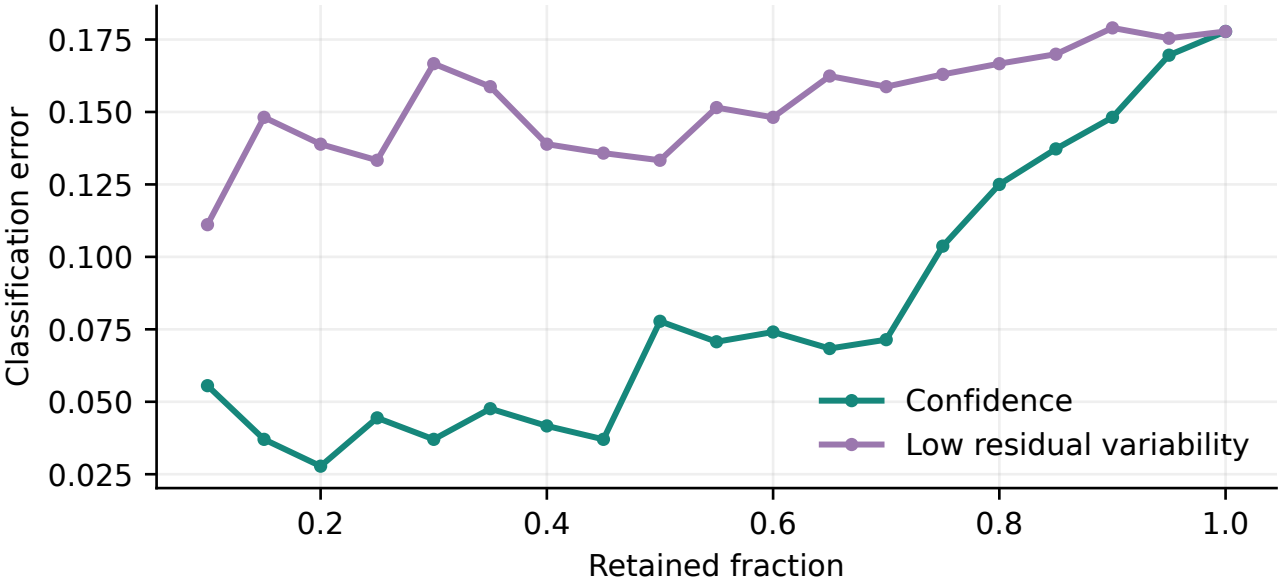
Empirical selective classification error on the 180 held-out MSSEG-2 test pairs at stress level four. Both rankings use identical DeltaAudit predictions; ranking by low local residual variability does not consistently identify the least erroneous cases.

## 6. Discussion

Conditioning candidate-region intensity measurements on surrounding residual tissue substantially improves the detection of subtle focal increments under acquisition mismatch. Within a two-stage workflow—where an upstream detector proposes regions of interest and DeltaAudit verifies interval change—the control ring acts as a local contrastive baseline for unmodeled nuisance variation. Each step of the normalization addresses a distinct artifact: global scalar affine fitting outside the candidate removes broad gain and offset shifts, subtracting the control-ring median locally cancels residual regional bias and smooth spatial intensity gradients, and scaling by the local MAD accounts for spatial variations in background noise. Compared with N4 bias correction and histogram matching, which optimize global intensity statistics, local control-ring referencing directly cancels residual regional drift immediately adjacent to the lesion. Moreover, because DeltaAudit relies on three physically interpretable features rather than high-dimensional convolutional filters, it exhibited stronger OOD generalization than Paired-CNN under unseen nonlinear bias fields, nonrigid warps, and native cross-scanner shifts.

Performance degradation at the highest stress setting (*ℓ* = 6) underscores the boundary between intensity normalization and geometric correspondence recovery. Once subpixel registration breaks down under large displacements and steep gradients, local intensity referencing cannot reconstruct missing spatial alignment. Equally important, the validity of the control ring rests on the assumption that surrounding tissue is biologically stable. In clinical scans, perilesional edema, adjacent satellite lesions, mass effect, or a resection cavity could contaminate *C*, either masking a true focal increase or generating false contrast. Incorporating automated ring-contamination checks and allowing the classifier to abstain when reference tissue is unreliable are natural next steps.

### 6.2. Clinical translation and limitations

Broadening this framework to routine clinical deployment requires prospective validation across additional imaging modalities, follow-up intervals, and upstream automated segmentation proposals generated without access to outcome labels. Explicit tracking of registration failures and external multi-site validation following established medical AI reporting standards [28] will be essential.

Several methodological boundaries of the current study should be noted. Our evaluation operated on two-dimensional axial MRI slices rather than full three-dimensional volumes, relied on pre-specified candidate masks, and focused specifically on hyperintense focal increases in T2-FLAIR imaging. Extending the pipeline to full 3D volumetric registration and multi-sequence MRI protocols will be important directions for future work.

## Conclusions

DeltaAudit integrates background intensity fitting and local control-ring statistics into longitudinal change verification, outperforming unnormalized subtraction and classical intensity-standardization baselines under acquisition mismatch on multi-scanner longitudinal brain MRI, while generalizing more reliably than a lightweight paired CNN under out-of-distribution nonlinear and nonrigid shifts. At the same time, our selective prediction results demonstrate that low local residual variability alone is an unreliable proxy for decision confidence. Together, these findings clarify both the value and the limits of local reference normalization for quantitative longitudinal imaging.

## Data and code availability

The longitudinal brain MRI data used in this study are publicly available through the MICCAI 2021 MSSEG-2 challenge portal. The evaluation pipeline and analysis scripts will be made publicly available upon publication, and are available from the corresponding author upon reasonable request in the interim.

## Conflicts of interest

The authors declare no conflicts of interest.

## Notes

### Competing Interest Statement

The authors have declared no competing interest.

## References

[1] J. B. A. Maintz, M. A. Viergever, A survey of medical image registration, Medical Image Analysis 2 (1998) 1–36.

[2] D. L. G. Hill, P. G. Batchelor, M. Holden, D. J. Hawkes, Medical image registration, Physics in Medicine and Biology 46 (2001) R1–R45.

[3] S. Hu, J. Wu, H. Ding, F. Zhu, Y. Liu, S. Xi, Taming neural fields with a frequency-lipschitz curriculum for sparse-view ct reconstruction, arXiv preprint 2611.15652 (2026).

[4] S. Xi, S. Hu, S. Wang, M. Safari, L. del Balzo, E. U. Karim, M. Hu, K. Zhang, T. Wang, R. R. Weichselbaum, et al., A radiographic world model for clinical reasoning and evidence generation, arXiv preprint 2609.07719 (2026).

[5] F. Maes, A. Collignon, D. Vandermeulen, G. Marchal, P. Suetens, Multimodality image registration by maximization of mutual information, IEEE Transactions on Medical Imaging 16 (1997) 187–198.

[6] B. B. Avants, C. L. Epstein, M. Grossman, J. C. Gee, Symmetric diffeomorphic image registration with cross-correlation: evaluating automated labeling of elderly and neurodegenerative brain, Medical Image Analysis 12 (2008) 26–41.

[7] G. Balakrishnan, A. Zhao, M. R. Sabuncu, J. Guttag, A. V. Dalca, Voxelmorph: A learning framework for deformable medical image registration, IEEE Transactions on Medical Imaging 38 (2019) 1788–1800.

[8] X. Lladó, O. Ganiler, A. Oliver, et al., Automated detection of multiple sclerosis lesions in serial brain mri, Neuroradiology 54 (2012) 787–807. doi:10.1007/s00234-011-0992-6.

[9] E. Dufresne, D. Fortun, S. Kremer, V. Noblet, A unified framework for focal intensity change detection and deformable image registration. application to the monitoring of multiple sclerosis lesions in longitudinal 3d brain mri, Frontiers in Neuroimaging 1 (2022) 1008128. doi:10.3389/fnimg.2022.1008128.

[10] M. Guizar-Sicairos, S. T. Thurman, J. R. Fienup, Efficient subpixel image registration algorithms, Optics Letters 33 (2008) 156–158. doi:10.1364/OL.33.000156.

[11] L. G. Nyul, J. K. Udupa, On standardizing the mr image intensity scale, Magnetic Resonance in Medicine 42 (1999) 1072–1081.

[12] N. J. Tustison, et al., N4itk: Improved n3 bias correction, IEEE Transactions on Medical Imaging 29 (2010) 1310–1320.

[13] P. J. Huber, Robust estimation of a location parameter, Annals of Mathematical Statistics 35 (1964) 73–101.

[14] P. J. Rousseeuw, C. Croux, Alternatives to the median absolute deviation, Journal of the American Statistical Association 88 (1993) 1273–1283.

[15] O. Ronneberger, P. Fischer, T. Brox, U-net: Convolutional networks for biomedical image segmentation, in: MICCAI, 2015, pp. 234–241.

[16] F. Isensee, P. F. Jaeger, S. A. A. Kohl, J. Petersen, K. H. Maier-Hein, nnu-net: a self-configuring method for deep learning-based biomedical image segmentation, Nature Methods 18 (2021) 203–211.

[17] B. H. Menze, et al., The multimodal brain tumor image segmentation benchmark (brats), IEEE Transactions on Medical Imaging 34 (2015) 1993–2024.

[18] O. Commowick, F. Cervenansky, F. Cotton, M. Dojat, Msseg-2 challenge proceedings: Multiple sclerosis new lesions segmentation challenge using a data management and processing infrastructure, in: MICCAI 2021–24th International Conference on Medical Image Computing and Computer Assisted Intervention, 2021, pp. 1–118.

[19] T. Fawcett, An introduction to roc analysis, Pattern Recognition Letters 27 (2006) 861–874.

[20] T. Saito, M. Rehmsmeier, The precision-recall plot is more informative than the roc plot when evaluating binary classifiers on imbalanced datasets, PLOS ONE 10 (2015) e0118432.

[21] G. W. Brier, Verification of forecasts expressed in terms of probability, Monthly Weather Review 78 (1950) 1–3.

[22] C. Guo, G. Pleiss, Y. Sun, K. Q. Weinberger, On calibration of modern neural networks, in: ICML, 2017.

[23] Y. Geifman, R. El-Yaniv, Selective classification for deep neural networks, in: NeurIPS, 2017.

[24] Y. Ovadia, et al., Can you trust your model’s uncertainty? evaluating predictive uncertainty under dataset shift, in: NeurIPS, 2019.

[25] F. Pedregosa, et al., Scikit-learn: Machine learning in python, Journal of Machine Learning Research 12 (2011) 2825–2830.

[26] S. van der Walt, et al., scikit-image: image processing in python, PeerJ 2 (2014) e453.

[27] A. Paszke, S. Gross, F. Massa, A. Lerer, J. Bradbury, G. Chanan, T. Killeen, Z. Lin, N. Gimelshein, L. Antiga, et al., Pytorch: An imperative style, high-performance deep learning library, in: Advances in Neural Information Processing Systems (NeurIPS), Vol. 32, 2019, pp. 8024–8035.

[28] J. Mongan, L. Moy, C. E. Kahn, Checklist for artificial intelligence in medical imaging (claim): A guide for authors and reviewers, Radiology: Artificial Intelligence 2 (2020) e200029.

